# A statistical framework for case-control T-cell receptor repertoire-wide association studies in HLA-related diseases: conditioning on HLA effects via TCR Occurrence Score

**DOI:** 10.64898/2026.12.01.770426

**Authors:** Takahiro Nishino, Kazuyoshi Ishigaki

## Abstract

**Motivation:** Polymorphisms in human leukocyte antigen (HLA) genes are a major confounding factor in T-cell receptor sequencing analysis. However, this confounding effect has not been systematically evaluated, and current adjustment methods rely on restricting analyses to specific HLA alleles. To date, no flexible statistical framework has been established that can effectively control for HLA confounding without sacrificing sample size or imposing explicit allele constraints.

**Results:** We demonstrated how uncontrolled HLA confounding leads to allele-driven false positives. To efficiently address this confounding, we introduce the TCR Occurrence Score (TOS), an integrative metric designed to represent the propensity of each clonotype to occur based on an individual’s HLA profile. By incorporating TOS as a covariate (TOS-conditioned regression), our framework enables the identification of true disease-associated clonotypes while effectively controlling for HLA confounding. A key advantage of TOS is that it consolidates an individual’s complex HLA background into a single variable. This eliminates the need for clonotype-specific HLA allele modeling and avoids model instability caused by incorporating multiple HLA alleles as covariates, enabling a unified, repertoire-wide association analysis across all available samples.

**Availability:** The code and tutorial of the proposed method are available on GitHub (https://github.com/takahiro-nishino/TOSC).

## Introduction

Genetic studies have established specific human leukocyte antigen (HLA) alleles as major risk factors for various immune-mediated diseases (IMDs) (Ghodke *et al*. 2005, Trowsdale and Knight 2013). The substantial magnitude of these effects is exemplified by the estimated odds ratio (OR) of 2.5 for *HLA-DRB1*01:03* in Crohn’s disease (Goyette *et al*. 2015), 17 for HLA-DR3/DR4 heterozygous genotype in type 1 diabetes (Noble and Valdes 2011), and 62 for *HLA-B*27:05* in ankylosing spondylitis (Cortes *et al*. 2015). However, the precise molecular mechanisms linking these genetic associations to immunopathogenesis remain poorly understood. Given that the T-cell receptor (TCR) directly interacts with HLA molecules and the antigens they present, identifying disease-associated clonotypes via TCR sequencing (TCR-seq) and elucidating their cognate antigens could provide a critical avenue for bridging this gap. To this end, numerous studies have profiled T-cell repertoires across diverse IMDs (Mitchell and Michels 2020, Mahdy *et al*. 2024).

Despite these efforts, TCR repertoire studies remain largely inconclusive or yield negative results for most diseases (Garrido-Mesa and Brown 2025), and have rarely succeeded in identifying cognate antigens. This stagnation may partly reflect the critical confounding role of HLA in TCR-seq analyses of IMDs. Although HLA alleles are established genetic risk factors for disease susceptibility, they also shape TCR repertoire patterns (DeWitt *et al*. 2018, Ishigaki *et al*. 2022). In a typical case-control study, cases and controls differ in the frequencies of HLA risk alleles. Because these alleles may also be associated with the occurrence of specific TCR clonotypes independently of disease immunopathogenesis, such differences can lead to the false identification of disease-associated clonotypes. Despite this well-recognized issue, many studies have not accounted for confounding by HLA in their analyses (Garrido-Mesa and Brown 2025). Even when studies have attempted to control for it, current strategies have largely been confined to restricting analyses to specific HLA alleles (ElAbd *et al*. 2025, Elyanow *et al*. 2025, ElAbd, Mahdy, and Franke 2026, Rawat *et al*. 2026). Although valid, these strategies rely heavily on prior knowledge of specific risk alleles and necessitate stringent allele-based filtering. Moreover, when analyses incorporate multiple HLA alleles, overly fine-grained stratification can lead to unstable statistical inference. To date, the field offers few statistical frameworks that can flexibly and effectively control for HLA confounding without imposing explicit allele-based constraints.

This widespread lack of adjustment for HLA confounding may partly reflect limitations of the statistical methods commonly used in TCR repertoire association studies. Fisher’s exact test is the commonly used approach (Mahdy *et al*. 2024) and has been widely applied to identify phenotype-associated clonotypes in large-scale TCR-seq studies of conditions such as cytomegalovirus (CMV) exposure (Emerson *et al*. 2017), primary sclerosing cholangitis (ElAbd *et al*. 2025), and type 1 diabetes (Rawat *et al*. 2026). However, the standard Fisher’s exact test cannot incorporate potential confounders such as HLA genotype. Binomial regression models offer a natural alternative by modeling clonotype occurrence as a binary outcome while accommodating HLA alleles and other covariates. Nevertheless, the field still lacks a thorough evaluation of how effectively binomial regression models adjust for HLA confounding in sparse TCR-seq data.

Here, we introduce the TCR Occurrence Score (TOS), an integrative metric designed to represent an individual’s HLA-predicted propensity to carry a given clonotype. TOS-conditioned (TOSC) regression, leveraging TOS as a covariate in binomial regression models, enables the identification of true disease-associated clonotypes while controlling for HLA effects. The key feature of TOS is that it consolidates an individual’s HLA profile into a single continuous variable. This eliminates the need for clonotype-specific HLA allele modeling and reduces the risk of unstable estimation caused by incorporating multiple HLA alleles as covariates, enabling repertoire-wide testing in a feasible manner. Our framework may facilitate the identification of disease-associated clonotypes after adjustment for HLA-related variation in clonotype occurrences, thereby accelerating subsequent investigation of antigen-specific responses in HLA-associated diseases.

## Methods

### Dataset

We downloaded the publicly available TCRβ repertoire sequence dataset from Emerson *et al*. (https://adaptivepublic.blob.core.windows.net/publishedproject-supplements/emerson-2017-natgen/emerson-2017-natgen.zip). CMV serostatus and HLA typing metadata associated with this dataset were obtained from DeWitt *et al*. via Zenodo (https://zenodo.org/record/1248193/files/pubtcrs_data_v1.tgz). From the original cohort (*N* = 666), we selected a total of 628 donors for whom complete genotype data were available across five HLA genes (*HLA-A*, *-B*, *-C*, *-DRB1*, and *-DQB1*). After excluding individuals with unknown CMV serostatus, we stratified the remaining donors into CMV-negative (*n* = 334) and CMV-positive (*n* = 271) datasets for subsequent analyses.

### Clonotype definition and data processing

We defined clonotypes by their V gene, J gene, and CDR3 amino acid sequence, integrating synonymous nucleotide sequences. We removed sequences annotated as unresolved in the V or J gene, as well as those lacking a CDR3 amino acid sequence. Furthermore, clonotypes with ambiguous V gene annotations (e.g., TCRBV20-or09_02) were removed. We filtered the clonotypes to retain only functional clonotypes whose CDR3 amino acid sequences started with cysteine (C) and ended with phenylalanine (F). We defined clonotypes shared by at least two donors as public clonotypes and selected them for subsequent analyses.

### Odds-ratio manipulation analysis to demonstrate allele-driven false positives

Among the CMV-negative donors (*n* = 334), 145 were positive for *HLA-A*02:01*. To generate simulated case and control groups (*n* = 167 per group), a specific number of *HLA-A*02:01*-positive donors was randomly allocated to approximate a target OR, and the remaining *HLA-A*02:01*-negative donors were then randomly assigned to yield a total of 167 donors per group. Target ORs were set to 1, 2, 4, 8, 16, and 32. To achieve these targets, the numbers of *HLA-A*02:01*-positive donors assigned to the case and control groups were allocated as follows (cases/controls): 72/73 (exact OR = 0.98) for a target OR of 1, 87/58 (exact OR = 2.04) for 2, 100/45 (exact OR = 4.05) for 4, 112/33 (exact OR = 8.27) for 8, 121/24 (exact OR = 15.67) for 16, and 129/16 (exact OR = 32.04) for 32. For each simulated dataset corresponding to the target ORs, public clonotypes shared by two or more donors (n = 4,272,510 clonotypes) were tested using a one-sided Fisher’s exact test on a 2 × 2 contingency table, tabulating donors based on phenotype (case/control) and clonotype (present/absent), following the method described by Emerson *et al*. To estimate the false discovery rate (FDR) via class-label shuffling (Storey and Tibshirani 2003), we generated null datasets by performing 100 permutations of phenotype labels and determined specific *P*-value thresholds corresponding to FDR < 0.05 for each target OR dataset based on these null datasets (Table S1).

Associations between clonotype presence and *HLA-A*02:01* allele carrier status (both coded as binary presence/absence) were evaluated across all CMV-negative donors. To ensure finite ORs across all evaluated clonotypes, the Haldane–Anscombe correction (Anscombe 1956, Haldane 1956) was applied by adding 0.5 to every cell of the 2 × 2 contingency table, regardless of the presence of zero counts. *Z*-scores were derived from the corrected values as *Z* = log(OR) /SE{log(OR)}.

### Development and performance evaluation of TOS

In CMV-positive donors, TCR–HLA association statistics were obtained for all HLA alleles present in at least five donors (3,214,770 public clonotypes × 97 alleles), following the same statistical procedure as the association analysis between clonotypes and *HLA-A*02:01*. Based on the ORs and *Z*-scores derived from CMV-positive donors, we calculated four distinct TOS candidates for each clonotype across individual CMV-negative donors. Each candidate score represents a distinct aggregation approach: *Z*-score averaging (Score 1), effect-size summation (Score 2), significance-filtered effect-size averaging (Score 3), and confidence-weighted effect-size averaging (Score 4). Their detailed calculation procedures are defined as follows:

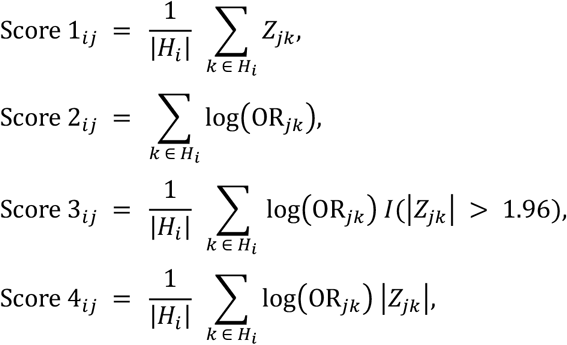

where *H_i_* denotes the set of HLA alleles with available TCR–HLA association statistics carried by individual *i*, and |*H_i_*| is the total number of HLA alleles in *H_i_*. OR*_jk_* and *Z_jk_* represent the odds ratio and *Z*-score for the association between clonotype *j* and HLA allele *k*, respectively. Here, *I*(·) is an indicator function that equals 1 if the condition (|*Z_jk_*| > 1.96) is satisfied, and 0 otherwise.

To evaluate the predictive performance of clonotype presence by these scores, the area under the receiver operating characteristic curve (AUC) values were calculated in CMV-negative donors for clonotypes present in both CMV-positive and CMV-negative donors, using the pROC package (Robin *et al*. 2011) in R version 4.2.3 software (R Foundation for Statistical Computing). To ensure stable evaluation of the AUC, we restricted our analysis to public clonotypes shared by 30 or more CMV-negative donors. As a benchmark, we computed the AUC for the most associated HLA allele corresponding to each clonotype based on the absolute *Z*-score derived from CMV-positive donors. In the case of ties in absolute *Z*-scores, one HLA allele was selected. Clonotypes whose single most associated HLA allele was absent in CMV-negative donors were removed; if alternative alleles tied for the maximum absolute *Z*-score, one of these alleles was selected for evaluation. Consequently, a total of 33,552 clonotypes meeting these criteria were included in the evaluation. For the most associated HLA alleles with negative *Z*-scores, the inverted AUC (1 − AUC) was used as the final AUC to evaluate overall discriminative power. For each clonotype, we evaluated the candidate score using ΔAUC, defined as the difference between its AUC and the AUC of the most associated HLA allele. The proportion of clonotypes with ΔAUC > 0 was evaluated using a binomial test.

### Performance evaluation of TOSC regression for suppressing allele-driven false positives

To investigate how conditioning on the TOS affects the association between TCR presence and group status, we constructed two logistic regression models: an unadjusted model (without TOS) and a TOS-conditioned (TOSC) model. The models are as follows:

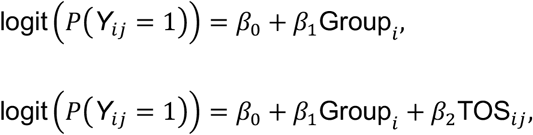

where the first model is the unadjusted model, the second model is the TOS-conditioned model, *Y_ij_* represents the presence of clonotype *j* in individual *i*, Group*_i_* indicates the case/control status of individual *i*, and TOS*_ij_* denotes the TOS value of individual *i* for clonotype *j*. For each model, the statistical significance of the Group term was computed via a likelihood ratio test comparing the full model containing the Group term against a reduced model excluding it. All models were fitted with Firth’s penalization (Firth 1993) to handle the sparsity of TCR-seq data, using the brglm2 package (Kosmidis 2026). For fits that did not converge under default settings, convergence was achieved by increasing the maximum number of iterations and modifying the step size and the response_adjustment parameter.

To reduce the multiple testing burden, we performed simulations to determine the minimum number of sharing donors required for a clonotype to be informative for statistical testing, which established a threshold of four donors (Supplementary Note and Fig. S1A). Consequently, among the clonotypes overlapping between CMV-positive and CMV-negative individuals (for which TOS can be calculated), we filtered for those shared by at least four donors in the CMV-negative group, yielding a final set of 885,749 clonotypes. We applied both the unadjusted and TOSC regression models to this subset of clonotypes within the same dataset used in the odds-ratio manipulation analysis to evaluate their performance. We determined specific *P*-value thresholds corresponding to FDR < 0.05 following the same permutation-based FDR estimation procedure as in the odds-ratio manipulation analysis (Table S2).

### Semi-simulation for benchmarking the sensitivity of TOSC regressions

For this simulation, we introduce the concept of frequency, defined as the probability of detecting a given clonotype in a sample. Although we do not model clonal expansion and treat clonotype presence as a binary phenotype, frequency must still be considered when simulating the data. In the observed data, we calculated each clonotype’s frequency as the proportion of reads assigned to that clonotype among the total reads for each donor.

To evaluate the sensitivity of detecting disease-associated clonotypes under realistic scenarios involving complex HLA confounding, we introduced *in silico* spike-ins—whose frequencies vary based on HLA allele carriage and disease status—as surrogates for true disease-associated clonotypes into the OR = 32 dataset generated from the Emerson *et al*. data. We assumed *HLA-A*02:01*-restricted disease-associated clonotypes under an HLA–disease interaction model. The spike-in clonotype frequency in *HLA-A*02:01* non-carriers was fixed at 1.0 × 10^-7^ regardless of disease status, whereas in *HLA-A*02:01*-positive controls, it was set to 1.0 × 10^-6^. For *HLA-A*02:01*-positive cases, the frequency of the spike-in clonotype was varied across five effect scenarios: 5.0 × 10^-5^ (true-effect spike-in #1), 2.0 × 10^-5^ (true-effect spike-in #2), 5.0 × 10^-6^ (true-effect spike-in #3), 2.0 × 10^-6^ (true-effect spike-in #4), and 1.0 × 10^-6^ (null spike-in). To evaluate sensitivity, a set of 20 distinct spike-in clonotypes was generated for each of the five effect scenarios (100 testing spike-ins in total). When we added only the spike-in clonotypes, whose frequencies varied according to disease status and HLA allele status, the frequencies of the observed (real) clonotypes were affected to different degrees across donors. To balance this effect, we added donor-specific synthetic clonotypes so that the total frequency of synthetic clonotypes was the same across all donors. These donor-specific synthetic clonotypes were excluded from statistical testing. The frequency of the observed clonotypes in the OR = 32 dataset was then scaled by (1 − total frequency of synthetic clonotypes). For each donor, we generated semi-synthetic repertoires by performing frequency-based random sampling (10^6^ reads per repertoire) based on the combined frequency distribution of real and synthetic clonotypes. The expected number of donors carrying the spike-in clonotype across scenarios is summarized in Table S3. Briefly, for a donor with clonotype frequency *p*, the probability of detection in a sampling depth of *S* = 10^6^ reads was calculated as 1 − (1 − *p*)*^S^*, and the expected carrier count for each group (disease and HLA allele status) was obtained by multiplying this probability by the number of donors in the group. Public clonotypes within these semi-synthetic repertoires were subjected to downstream analysis. TCR–HLA association statistics for spike-ins were obtained using semi-synthetic repertoires derived from CMV-positive donors, all of whom were treated as the control group. For real clonotypes, TCR–HLA association statistics were used without modification as derived from the original dataset. Based on these TCR–HLA association statistics, we calculated TOS (Score 4) for public clonotypes present in the semi-synthetic repertoires of CMV-negative donors. To evaluate the sensitivity of TOSC regression to detect disease-associated clonotypes, we constructed four TOSC regression models: logistic additive, complementary log-log (cloglog) additive, logistic interaction, and cloglog interaction models. The models are as follows:

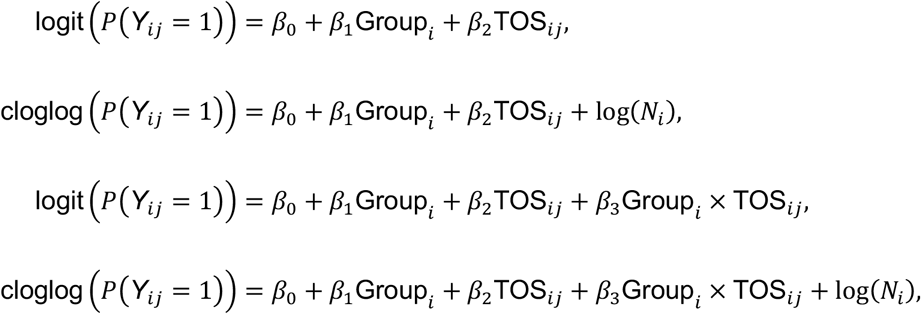

where *N_i_* represents the total number of reads in individual *i*, and its natural logarithm log(*N_i_*) is included as an offset term in the cloglog models to account for variations in sequencing depth among individuals. In this semi-simulation, *N_i_* corresponds to the total sampling size of 10^6^ for each individual. The likelihood ratio test was applied to the Group term in additive models, while in interaction models, the full model was compared against a reduced model excluding both the Group main effect and the interaction term between Group and TOS. All models were fitted with Firth’s penalization following the same procedure described above. Based on the simulations determining the minimum number of sharing donors, we set a cutoff of four or more sharing donors for both logistic and cloglog models (Supplementary Note and Fig. S1). Consequently, in the semi-simulation, a total of 803,755 clonotypes, including 100 spike-ins (80 true-effect spike-ins and 20 null spike-ins), were tested. For comparison, we evaluated unadjusted logistic and cloglog models across all CMV-negative donors. In addition, one-sided Fisher’s exact test was applied across all CMV-negative donors as well as restricted to *HLA-A*02:01* carriers (testing 645,773 clonotypes shared by two or more carriers). At a given *P*-value threshold, the false discovery proportion (FDP) was defined as the number of significant clonotypes other than true-effect spike-ins (i.e., null spike-ins and real clonotypes) divided by the total number of significant clonotypes. We determined the *P*-value threshold corresponding to an FDP of less than 0.05 or 0.10 and evaluated sensitivity as the proportion of true-effect spike-ins correctly identified as significant for each scenario (Table S4). Sensitivity was also evaluated under the Bonferroni-corrected significance threshold (*P* < 0.05/803,755 for analyses across all CMV-negative donors, and *P* < 0.05/645,773 for the *HLA-A*02:01*-restricted Fisher’s exact test).

## Results

### Uncontrolled HLA confounding induces allele-driven false positives in HLA-risk contexts

HLA confounding in TCR-seq analysis is widely recognized, yet its impact on allele-driven false associations has not been systematically evaluated. To demonstrate the consequences of conducting a typical TCR association study without controlling for HLA effects, we performed an odds-ratio manipulation analysis using the publicly available dataset from Emerson *et al*. To establish a null condition with respect to the known phenotype, we restricted the cohort to CMV-negative donors and randomly assigned them into two groups while imposing target ORs for the association between group membership and *HLA-A*02:01* carriage (OR = 1, 2, 4, 8, 16, and 32) (Fig. 1A). We then applied Fisher’s exact test to compare the occurrence of each TCR between the two groups and assessed how increasing OR induced *P*-value inflation.

**Figure 1.**
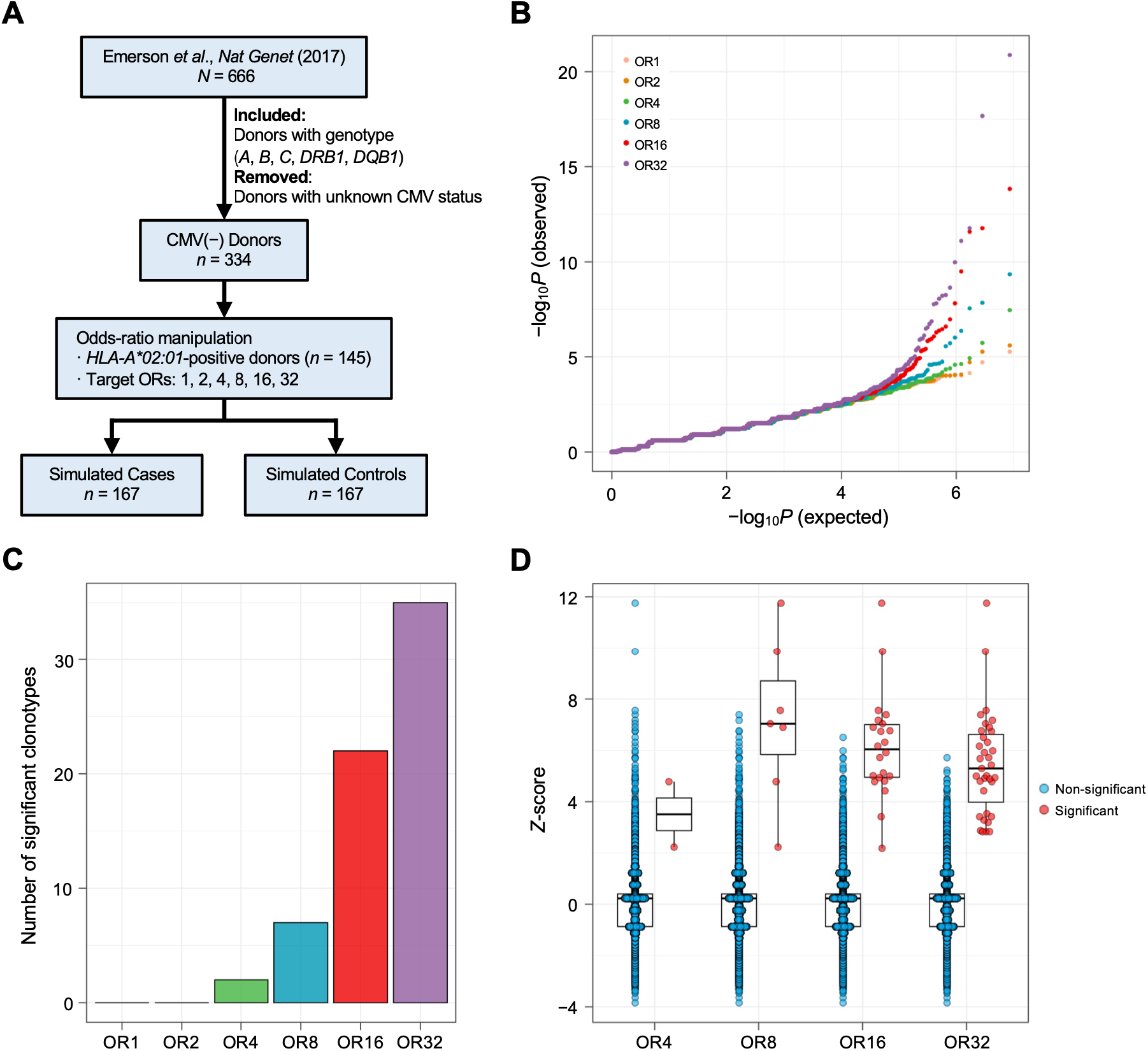
Odds-ratio manipulation analysis design and evaluation for the effects of HLA confounding on TCR-seq association analyses under allele imbalance. (A) Schematic workflow of the odds-ratio manipulation analysis to evaluate HLA confounding effects under various ORs. (B) Quantile-quantile plot for clonotype association tests under the null phenotype across various ORs. Colors indicate different OR settings. (C) Number of significant clonotypes (FDR < 0.05) across various OR datasets. (D) Comparison of *HLA-A*02:01* association strength between significant and non-significant clonotypes. The *y*-axis represents *Z*-scores for association with *HLA-A*02:01* in the CMV-negative dataset. Each dot represents a clonotype. Box plots and dots are colored by significance (red, FDR < 0.05; blue, FDR ≥ 0.05).

We found that TCR association signals were inflated at ORs greater than 4, with systematically smaller *P*-values than those observed at an OR of 1 (Fig. 1B). Accordingly, the number of significant clonotypes increased as the OR increased (FDR < 0.05) (Fig. 1C and Table S1). To characterize these clonotypes, we assessed the magnitude of their association with *HLA-A*02:01*. Clonotypes with significant *P*-values showed stronger associations with *HLA-A*02:01* than non-significant clonotypes (Fig. 1D). Notably, at ORs of 8 or higher, the clonotypes most strongly associated with *HLA-A*02:01* were predominantly identified as significant in the group comparison. These findings indicate that low *P*-values primarily captured *HLA-A*02:01*-associated clonotypes arising from differences in HLA allele carriage between the groups. Overall, our odds-ratio manipulation analysis demonstrated that the conventional analytical approach without accounting for HLA confounding produces allele-driven false positive associations when HLA allele frequencies differ between groups.

### Development of TCR Occurrence Score

Straightforward approaches to address HLA confounding effects include restricting analyses to specific HLA-defined subgroups or incorporating HLA alleles directly as covariates. However, because HLA genes are highly polymorphic and multi-allelic, such approaches suffer from excessive stratification or model instability due to high dimensionality. Therefore, the ideal HLA-controlling covariate is a single variable that consolidates an individual’s HLA profile. To fulfill this need, we formulated the TCR Occurrence Score (TOS), a single metric that estimates an individual’s propensity to carry a given clonotype by aggregating TCR–HLA association statistics across their HLA profile.

To optimize the ability of TOS to predict the occurrence of individual clonotypes, we designed four TOS candidates using different aggregation approaches: *Z*-score averaging (Score 1), effect-size summation (Score 2), significance-filtered effect-size averaging (Score 3), and confidence-weighted effect-size averaging (Score 4) (Methods). We benchmarked them against the predictive performance of the single most strongly associated HLA allele (single-HLA-allele approach). The TCR–HLA association statistics used to derive the candidate scores were estimated in a CMV-positive dataset, ensuring independence from the CMV-negative dataset used for TOS application and validation (Fig. 2A). To ensure robust estimation of AUC values, we evaluated the ability of each candidate score to predict the presence of clonotypes detected in at least 30 individuals in the CMV-negative dataset.

**Figure 2.**
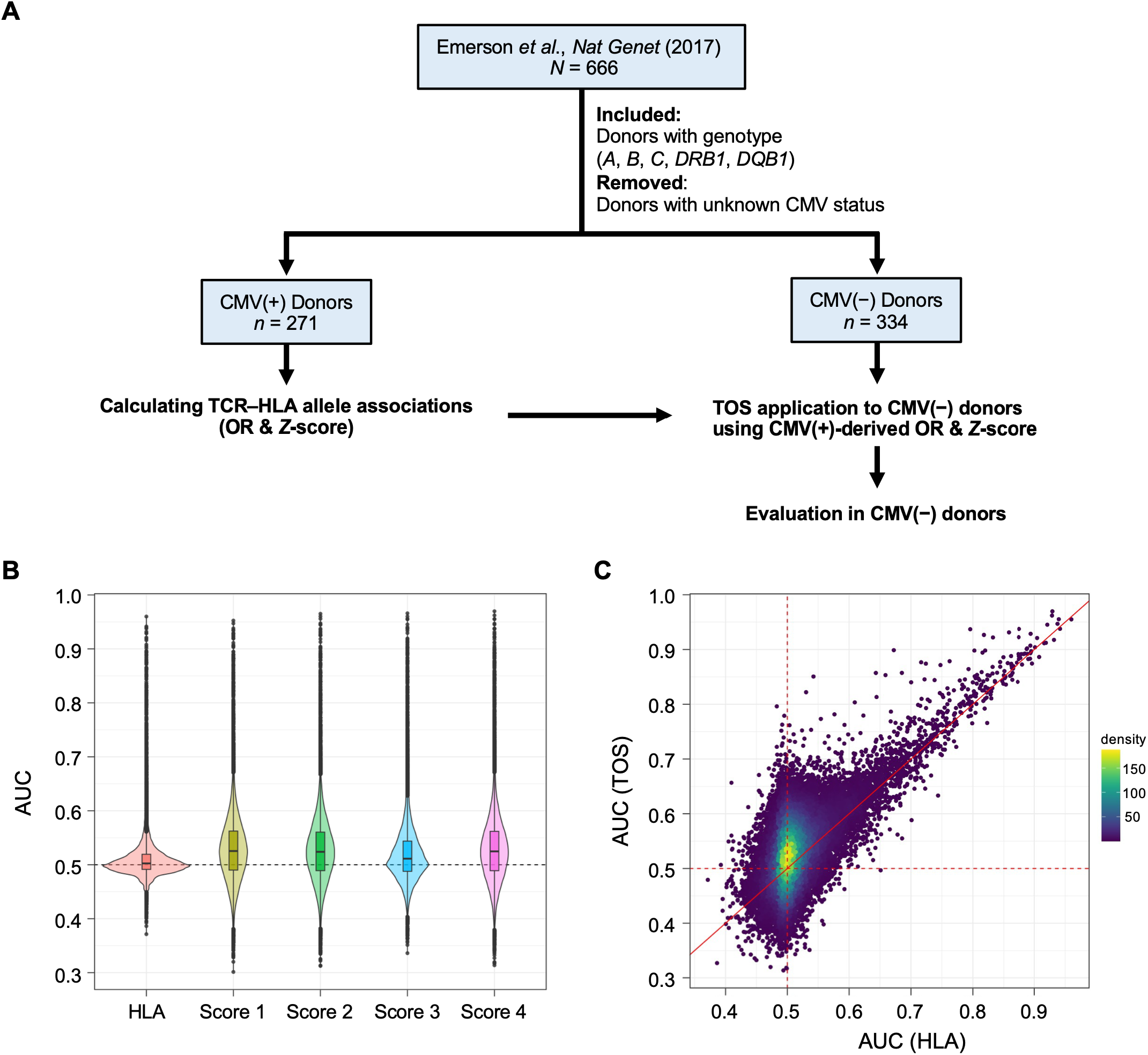
Calculation of TOS and its performance evaluation. (A) Schematic workflow of data splitting for TOS calculation and performance evaluation. (B) Distribution of AUC values for the most associated HLA allele and TOS candidates (Scores 1–4), presented as violin and box plots. (C) Comparison of AUC between the most associated HLA allele and TOS (Score 4). In the density scatter plot, each dot represents a clonotype. The red solid line represents *y* = *x*.

While the median AUC for the single-HLA-allele approach was approximately 0.5, all four candidate scores demonstrated an overall upward shift in their AUC distributions (Fig. 2B). To quantify this predictive gain, we evaluated the change in AUC (ΔAUC) relative to the single-HLA-allele approach for each clonotype. Except for Score 3, the candidate scores exhibited similar performance in terms of both ΔAUC magnitude and the proportion of clonotypes with positive ΔAUC (Fig. S2 and Table S5). Consequently, we selected Score 4 for downstream analyses, as it yielded the highest proportion of clonotypes with a positive ΔAUC. Score 4 performed comparably to the single-HLA-allele approach for clonotypes for which the latter achieved an AUC > 0.6, while improving predictive performance for clonotypes with single-HLA-allele AUCs around 0.5 (Fig. 2C). Together, these results indicate that TOS can summarize information from individual HLA profiles in a single metric that predicts clonotype occurrence.

### TOS-conditioned regression suppresses allele-driven false positives

Having established that TOS captured HLA-related variation in clonotype occurrence, we next examined whether conditioning on TOS reduced allele-driven false positives. We first confirmed that replacing Fisher’s exact test with an unadjusted logistic regression model did not by itself eliminate these confounding-induced associations. We applied logistic regression to previously generated two-group comparisons among CMV-negative donors, spanning a range of *HLA-A*02:01* carriage ORs. As observed with Fisher’s exact test, *P*-value inflation became more pronounced as the *HLA-A*02:01* OR increased (Fig. 3A). By contrast, TOS-conditioned regression (TOSC regression), which incorporated TOS as a covariate in the logistic regression model, effectively suppressed *P*-value inflation even in datasets at high ORs (Fig. 3B). TOSC regression substantially reduced the number of allele-driven false positive clonotype associations in datasets with high ORs (FDR < 0.05; Fig. 3C and Table S2).

**Figure 3.**
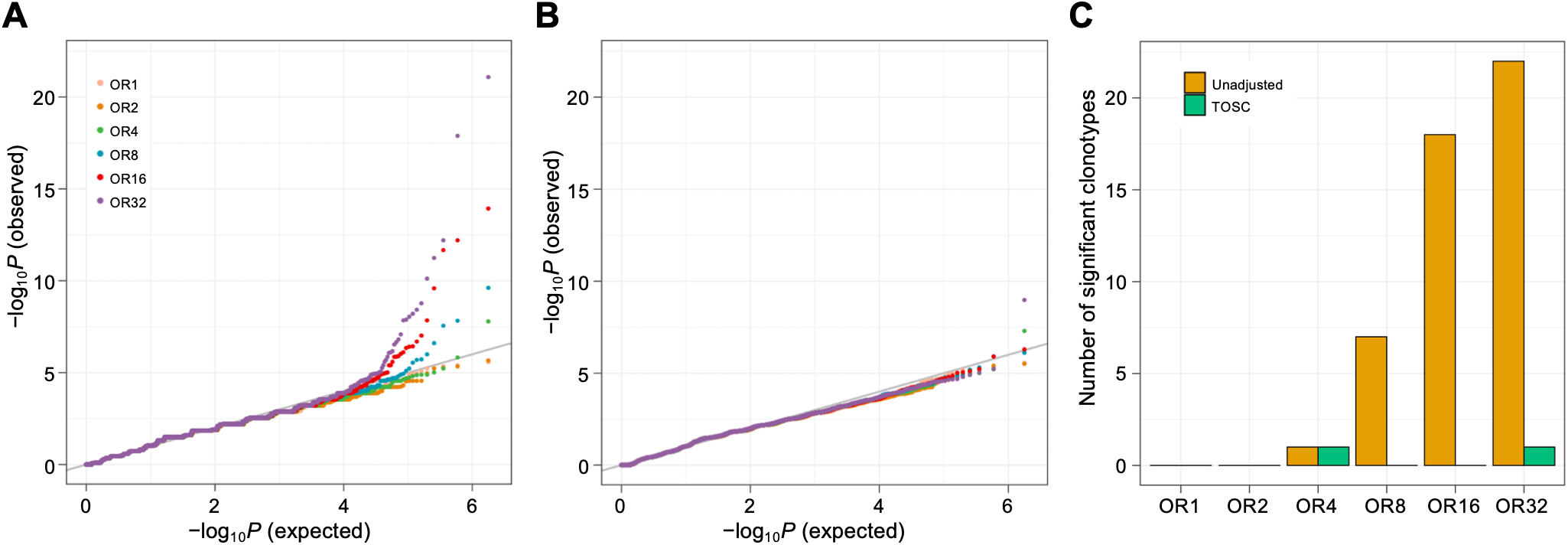
Comparison of HLA allele-driven false positives between regression models with and without TOS. Quantile-quantile plots for clonotype association tests under the null phenotype across various ORs (A) without TOS and (B) with TOS. The gray line represents *y* = *x*. (C) Number of significant clonotypes (FDR < 0.05) across various OR datasets with and without TOS.

TOSC regression yielded only one false positive clonotype at each of the ORs of 4 and 32. To investigate why TOSC regression failed to suppress these false positives, we examined the characteristics of these two clonotypes. For both clonotypes, the association statistics for the manipulated allele (*HLA-A*02:01*) differed substantially between the CMV-positive dataset (used to compute the OR and *Z*-score weights for TOS) and the CMV-negative dataset (used for TOS application) (Table S6). For the OR4 clonotype, the direction of association with *HLA-A*02:01* was discordant between the two cohorts. For the OR32 clonotype, the association with *HLA-A*02:01* was much weaker in the CMV-positive dataset than in the CMV-negative dataset; instead, the OR32 clonotype showed its strongest association with *HLA-DRB1*08:02* (frequent in populations of Native American ancestry) in the CMV-positive dataset, whereas the corresponding allele was *HLA-A*02:01* in the CMV-negative dataset. Thus, the incomplete corrections may reflect discrepancies in TCR–HLA association statistics driven by ancestral or population structure differences between the reference dataset used for metric derivation and the target dataset analyzed using TOSC regression. Overall, incorporating TOS as a covariate substantially reduced allele-driven false positive clonotype associations.

### TOSC regressions distinguish true disease-associated signals from allele-driven bias

Encouraged by the ability of TOSC regression to suppress allele-driven false positives, we next evaluated whether it can detect true disease-associated clonotypes while maintaining this control. To model truly disease-associated clonotypes under a realistic scenario that preserves complex TCR–HLA associations, we generated HLA-restricted spike-in clonotypes. The occurrence probabilities of these clonotypes were determined by disease status, HLA carriage, and their interaction, allowing us to precisely control the HLA-dependent disease association of each clonotype. We generated both true-effect spike-ins, which had a disease effect with four gradient scenarios (#1–#4: 5.0 × 10^-5^ to 2.0 × 10^-6^), and null spike-ins, which had no disease effect. We added these spike-in clonotypes to the clonotype-frequency distributions of the previously generated dataset with an *HLA-A*02:01* carriage OR of 32 and generated semi-synthetic repertoires (Fig. 4A and Methods).

**Figure 4.**
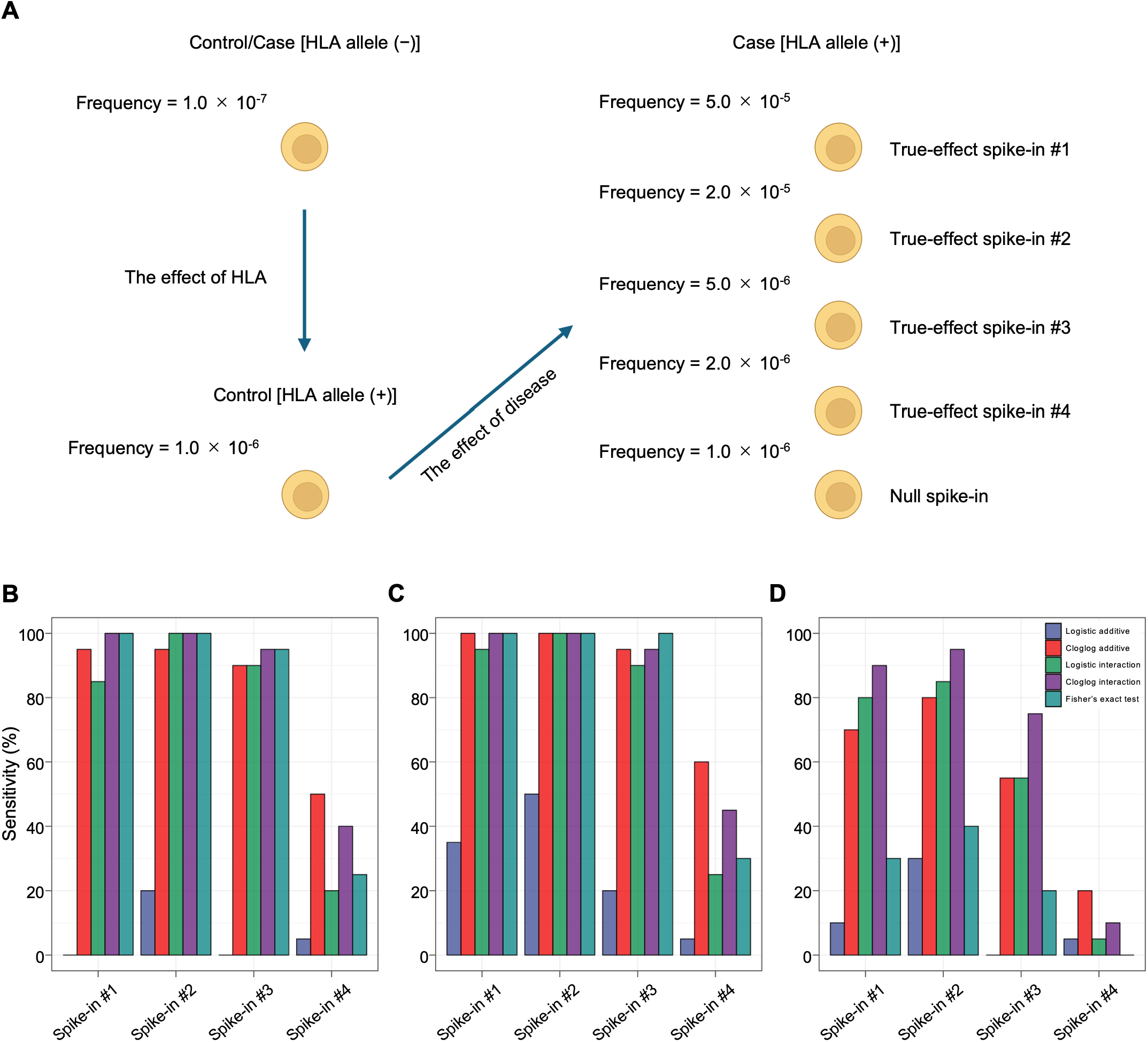
Semi-simulation design and the sensitivities of tested models. (A) Illustration of the assumed model for clonotype spike-ins in the semi-simulation. The frequencies of spike-in clonotypes vary depending on disease status and the presence of the specified HLA allele (created with BioRender.com). Sensitivities (%) for detecting true-effect spike-ins across different scenarios evaluated at *P*-value thresholds corresponding to (B) FDP < 0.05 and (C) FDP < 0.10, and under (D) the Bonferroni-corrected significance threshold. Bar plots are colored by model type (logistic additive model, cloglog additive model, logistic interaction model, cloglog interaction model, and Fisher’s exact test restricted to *HLA-A*02:01* carriers).

To evaluate the versatility of TOSC regression, we incorporated TOS into two binomial regression frameworks: logistic regression and cloglog regression. The cloglog model can be interpreted as modeling binary detection arising from an underlying event-count process: the response is 0 when no event is observed and 1 when one or more events are observed. For comparison, we also performed Fisher’s exact test using either the entire CMV-negative cohort or a subcohort restricted to *HLA-A*02:01*-positive donors.

As expected, models without TOS exhibited *P*-value inflation for both null spike-in and non-spike-in allele-associated clonotypes (Fig. S3). By contrast, all evaluated TOSC regression models suppressed this inflation. The true-effect spike-ins retained low *P*-values, particularly when the difference in their occurrence frequencies between cases and controls was large.

We next evaluated the sensitivity for detecting true-effect spike-in clonotypes at *P*-value thresholds controlling the FDP below 0.05 or 0.10, as well as at a Bonferroni-corrected significance threshold. Across all thresholds, the logistic additive model exhibited the lowest sensitivity (Fig. 4B–D and Table S4). Adding a disease-by-TOS interaction term substantially improved the sensitivity of the logistic model at both FDP-controlled thresholds, achieving a sensitivity above 85% for spike-ins at frequency levels #1–#3. Both the cloglog additive model and the cloglog interaction model similarly achieved sensitivities above 85% for frequency levels #1–#3 at both FDP-controlled thresholds. For the lowest-frequency spike-ins (#4), the cloglog-based models outperformed both logistic-based models and the *HLA-A*02:01*-restricted Fisher’s exact test.

At the Bonferroni-corrected threshold, the logistic interaction model and both cloglog-based models maintained sensitivities of 70% or higher for spike-ins at frequency levels #1 and #2, and above 50% for those at level #3 (Fig. 4D and Table S4). By contrast, the *HLA-A*02:01*-restricted Fisher’s exact test showed a marked loss of sensitivity. Together, these findings indicate that TOSC regression models—particularly the interaction-containing logistic model and the cloglog-based models—distinguished true disease-associated signals from allele-driven false associations while retaining substantial sensitivity, even under stringent significance thresholds.

## Discussion

In this study, we systematically evaluated the confounding effect of HLA and introduced TOS and TOSC regression as a solution to address HLA-driven confounding. This provides a distinct advantage over stratification and straightforward conditional approaches, which depend on prior knowledge of specific risk alleles. Analyses restricted to a single pre-selected risk allele may fail to suppress confounding signals since some diseases have multiple HLA risk alleles. For example, Raychaudhuri *et al*. showed that amino acid variations in *HLA-B* and *HLA-DPB1* contribute to seropositive rheumatoid arthritis risk independently of those in *HLA-DRB1*. This implies that an analysis restricted solely to *HLA-DRB1* alleles cannot rule out potential differences in *HLA-B* and *HLA-DPB1* allele frequencies between cases and controls. Consequently, even after analyses are restricted to specific *HLA-DRB1* alleles, the detected signals may remain contaminated by confounding from unadjusted HLA alleles. While it is theoretically possible to simultaneously stratify by or condition on all potential risk alleles, this could lead to overly fine-grained stratification or model instability in practice. Such approaches require large sample sizes to ensure robust analyses, as well as rigorous prior assessment to identify which HLA alleles act as confounders. In contrast, TOSC regression enables adjustment for HLA confounding effects while fully utilizing all available samples and avoiding model instability.

The strength of TOSC regression is its simplicity and wide applicability. Because it simply includes TOS as a model covariate, it is compatible with various regression models. Indeed, in this study, we applied the TOSC model not only to logistic regression, a widely used model for binary outcomes, but also to cloglog regression. Although cloglog regression is rarely used in case-control TCR-seq studies, it is a reasonable option given the characteristics of the binary approach, which rounds any count of ≥ 1 to 1. In our semi-simulation, the cloglog-based regression showed high sensitivity, whereas the logistic additive model—which is commonly favored as the primary choice in such analyses— exhibited poor sensitivity. These results should be interpreted with caution because the true model was defined with an interaction between HLA and disease, meaning that models without this interaction represent misspecification. However, an HLA–disease interaction is a biologically plausible scenario. Therefore, in real-world data where the true underlying model is unknown, caution may be warranted before applying a logistic additive model solely based on the binary nature of the outcome. While this study adopted a minimal set of variables for proof-of-concept purposes, models can easily be extended to include TOS and multiple additional covariates—such as sex, treatment history, and non-HLA genotypes— when supported by an adequate sample size. The flexibility of TOSC regression provides researchers with a practical option to explore diverse models—encompassing different link functions such as cloglog as well as additional covariates—tailored to the underlying data-generating process.

Furthermore, the framework proposed in this study could potentially be extended to testing at the TCR cluster level. Although we performed statistical testing at the strict clonotype level, testing at the level of TCR clusters by grouping similar clonotypes has been employed to partially overcome the sparsity of TCR repertoire data (Mayer-Blackwell *et al*. 2021, Yohannes *et al*. 2021, Musvosvi *et al*. 2023, Yu *et al*. 2024, Rawat *et al*. 2026). It may be possible to perform TOSC regression by calculating a cluster-level TOS for each TCR cluster. However, ensuring the consistency and robustness of TCR clusters across different datasets remains a critical aspect for future studies.

A common strategy for identifying disease-associated clonotypes in bulk TCR-seq data, including the approach used in this study, is to encode each clonotype as present or absent in each individual. Although such occurrence-based methods discard within-sample abundance information, they may be less sensitive to experimental noise in abundance estimates, which remain difficult to quantify accurately in bulk assays.

Count-based methods, often adapted from transcriptomic analyses, may complement this approach by capturing differences in within-sample clonotype abundance, including those arising from clonal expansion. However, their statistical robustness in bulk TCR-seq data requires further evaluation (Buytenhuijs *et al*. 2026). Although the TOS framework could potentially be extended to count-based analyses, its validity in this setting would need to be established because the relationship between HLA genotype and the extent of clonotype expansion may differ from that between HLA genotype and clonotype occurrence.

There are several limitations in this study. TOSC regression requires TCR–HLA association statistics in a reference dataset distinct from the target case-control dataset. Therefore, TOSC regression cannot be applied to clonotypes that are absent from the reference dataset. To capture disease-associated clonotypes, the reference dataset needs to cover a substantial range of clonotypes, including those associated with specific diseases. As TCR-seq studies continue to accumulate and expand in scale, we expect this limitation will be attenuated in the future. As a pragmatic interim solution, utilizing a disease cohort as a reference dataset could reduce the omission of disease-associated clonotypes. The reference dataset should ideally be homogeneous with respect to TCR–HLA associations. If a reference cohort includes both cases with HLA-associated diseases and healthy individuals, disease signals may be introduced into the TCR–HLA association statistics, potentially impacting the behavior of TOSC regression. Furthermore, differences in population structure between target and reference datasets could affect performance. Indeed, while we demonstrated the overall utility of TOSC regression in a multi-ethnic dataset, a slight correction failure—likely attributable to population stratification—was observed for one clonotype each at ORs of 4 and 32. Therefore, the target and reference datasets are ideally derived from the same ancestry. Although cross-population applicability relies on the ancestral consistency of TCR–HLA associations, investigating this issue remains a future task due to the current lack of ancestral diversity in published TCR-seq datasets (Huang *et al*. 2021), even more so for those with both HLA genotyping and sufficient sample size.

Methodologically, the calculation of TOS can be further optimized. In this study, thresholding based on the significance of TCR–HLA associations underperformed a simple summation of associations in predicting TCR occurrence. This underperformance may be partly attributed to an insufficient sample size for detecting subtle effects. Consequently, with a larger dataset, a thresholding strategy utilizing an optimal significance cutoff may be an effective option. In addition, TOS calculations in this study did not account for the linkage disequilibrium (LD) relationships among HLA alleles. As a future direction, incorporating sophisticated LD modeling—similar to approaches used in polygenic risk score methodologies (Vilhjálmsson *et al*. 2015, Mak *et al*. 2017, Ge *et al*. 2019)—could improve the predictive power of TOS. However, given that the HLA region exhibits complex LD patterns compared to other genomic regions, effectively leveraging LD information may present significant technical challenges.

Finally, although we demonstrated a proof-of-concept using the Emerson *et al*. dataset, which is accompanied by HLA genotyping, we have not yet evaluated the performance of TOSC regression in HLA-associated disease cohorts. This limitation arises not only from the lack of publicly available TCR-seq datasets for HLA-associated diseases with both HLA genotyping and sufficient sample sizes, but also from the paucity of functionally validated disease-associated clonotypes required for benchmarking. It should be noted that, as with association analyses in general, clonotypes highlighted by TOSC regression do not necessarily imply direct pathogenicity. TOSC regression serves to prioritize disease-relevant clonotypes by separating disease signals from HLA-associated confounding signals. Additional functional experiments are required to establish pathogenicity.

Despite these limitations, TOSC regression represents a novel approach that overcomes the statistical challenge of highly polymorphic, multi-allelic HLA genes by introducing a simple summary score. Our proposed statistical framework will broadly facilitate linking TCR-seq data to disease phenotypes, particularly for autoimmune and other diseases where HLA confounding is non-negligible.

## Acknowledgements

The super-computing resource was provided by Human Genome Center, the Institute of Medical Science, the University of Tokyo. This work was supported by RIKEN Junior Research Associate Program. Gemini (Google) and ChatGPT (OpenAI) were used for language translation and editing to improve clarity, as well as for assistance in finding coding errors and for code optimization. The authors carefully reviewed and edited the AI-assisted content as needed, and accept full responsibility for the accuracy and integrity of the work.

## Author contributions

Takahiro Nishino (Conceptualization [lead], Methodology [lead], Formal analysis [lead], Data Curation [supporting], Visualization [lead], Writing - Original Draft [lead], Writing - Review & Editing [equal]) and Kazuyoshi Ishigaki (Supervision [lead], Resources [lead], Data Curation [lead], Project administration [lead], Writing - Review & Editing [equal])

## Data availability

The Emerson *et al*. dataset is available at https://adaptivepublic.blob.core.windows.net/publishedproject-supplements/emerson-2017-natgen/emerson-2017-natgen.zip. CMV serostatus and HLA typing metadata associated with this dataset are available on Zenodo at https://zenodo.org/record/1248193/files/pubtcrs_data_v1.tgz.

