## Supplementary_material for "A statistical framework for case-control T-cell receptor repertoire-wide association studies in HLA-related diseases: conditioning on HLA effects via TCR Occurrence Score"

### Table of contents



- **Supplementary Note**

  Determination of the minimum donor-sharing threshold for logistic and cloglog regression models ... 1

- **Supplementary Figures**

  1. Figure S1. Determination of the minimum number of sharing donors for association testing using simulation ... 2
  2. Figure S2. Performance comparison of TOS candidates ... 3
  3. Figure S3. Comparison of *P*-values for regression models with and without TOS adjustment and for Fisher’s exact test across all donors versus *HLA-A*02:01* carriers ... 4

### Supplementary Note. Determination of the minimum donor-sharing threshold for logistic and cloglog regression models

To determine the minimum number of sharing donors required for a clonotype to be informative for statistical testing, we performed simulations using logistic and cloglog regression models with Firth's penalization. Public donor counts were varied from 2 to 10 across total sample sizes of $N = 200$, 1000, 2000, and 4000 (balanced case-control ratio). For each scenario, the TCR presence/absence status across the case and control groups was randomly shuffled 10,000 times, thereby randomly allocating TCR-positive occurrences between the two groups. Since simulating realistic TOS values is difficult due to the requirement of complex donor HLA profiles, the evaluation was conducted using unadjusted models (Firth's penalized logistic or cloglog regression) without the TOS covariate. Even under the most extreme condition where all TCR-positive occurrences belonged to one group, clonotypes present in three or fewer donors could not achieve nominal significance ($P < 0.05$) in either logistic or cloglog regression models under any sample size (Fig. S1). Consequently, a minimum sharing threshold of four donors was established for all analyses (including interaction models) using logistic and cloglog frameworks.

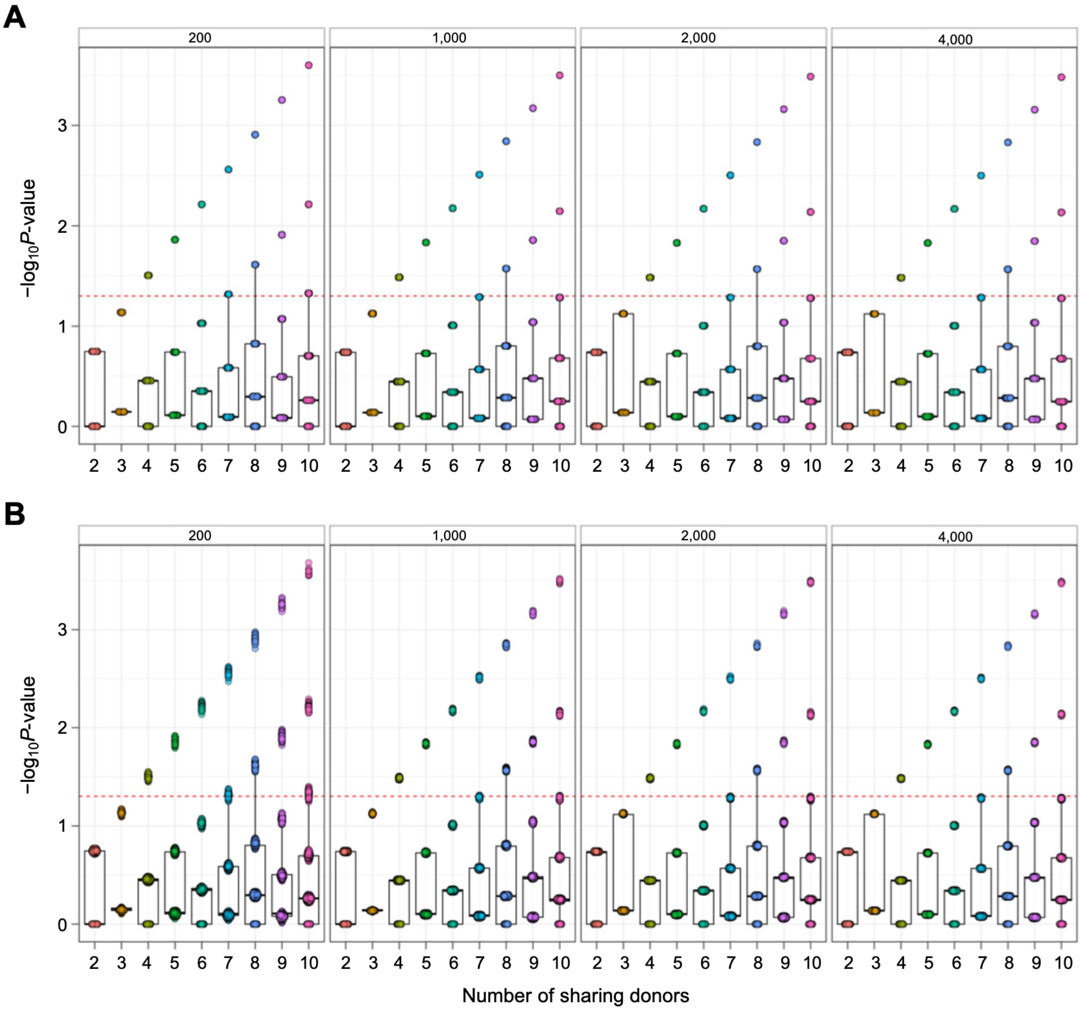


**Figure S1** Determination of the minimum number of sharing donors for association testing using simulation. Distributions of *P*-values (*y*-axis; –log10-transformed) against the number of sharing donors (*x*-axis) across varying total sample sizes ($N$ = 200, 1000, 2000, and 4000) for (A) logistic regression and (B) cloglog regression models. Box plots display the median and interquartile range. The horizontal red dashed line indicates the nominal significance threshold ($P = 0.05$).

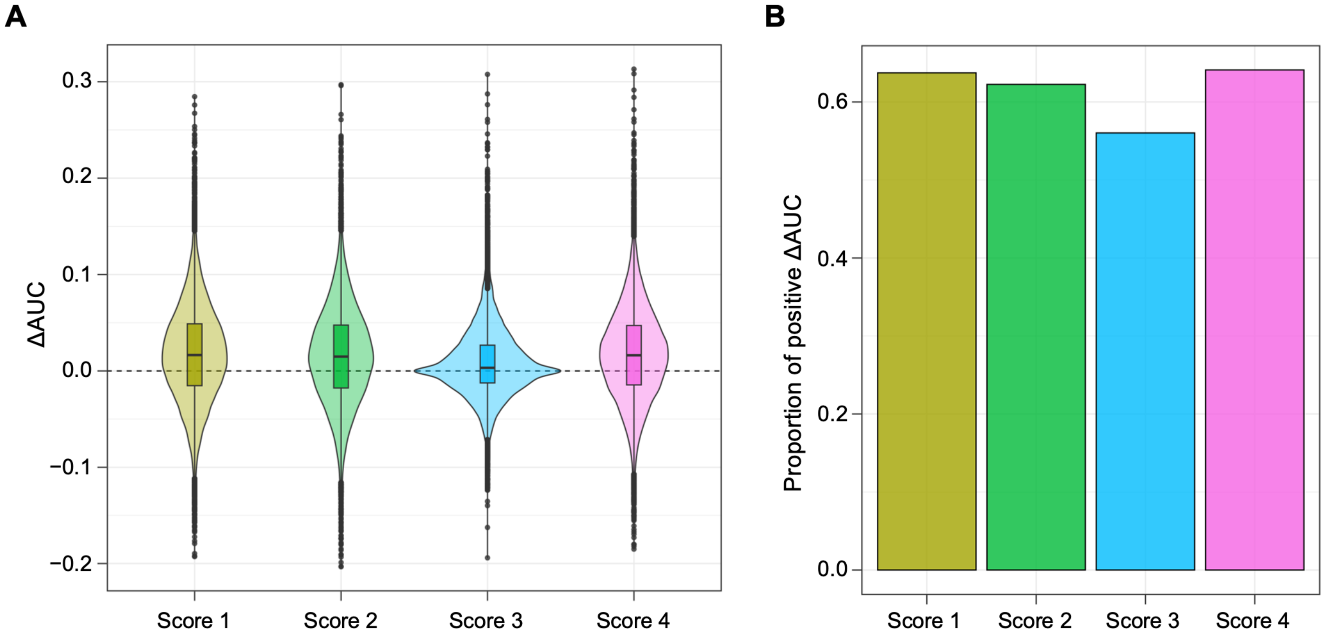


**Figure S2** Performance comparison of TOS candidates. (A) Distributions of ΔAUC across TOS candidates (Scores 1–4), presented as violin and box plots. (B) Proportion of clonotypes with positive ΔAUC.

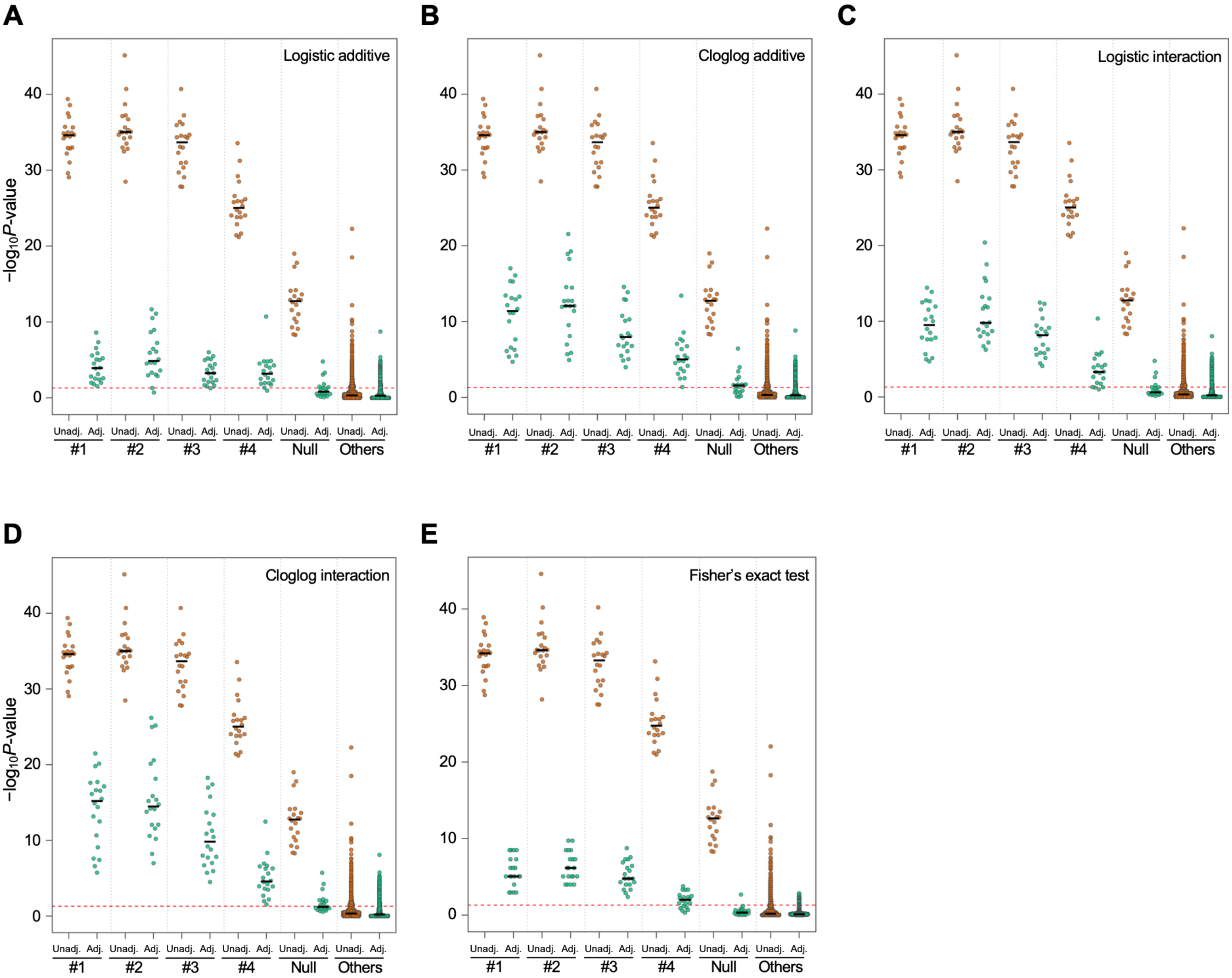


**Figure S3** Comparison of *P*-values for regression models with and without TOS adjustment and for Fisher’s exact test across all donors versus *HLA-A*02:01* carriers. Distributions of *P*-values (*y*-axis; –log10-transformed) for clonotype association tests across true-effect spike-ins (#1–#4), null spike-ins, and original dataset clonotypes (*x*-axis). Results are shown for (A) logistic additive model, (B) cloglog additive model, (C) logistic interaction model, (D) cloglog interaction model, and (E) Fisher’s exact test. Orange dots represent unadjusted models (or Fisher’s exact test across all CMV-negative donors), and green dots represent models with TOS adjustment (or Fisher’s exact test restricted to *HLA-A*02:01* carriers). Horizontal black bars indicate median values. The horizontal red dashed line represents the nominal significance threshold ($P = 0.05$). Unadj., unadjusted; Adj., adjusted.
